# *Wolbachia*-mediated tolerance against heat exposure in *Nasonia vitripennis*

**DOI:** 10.64898/2026.12.22.776211

**Authors:** Alok Tiwary, Ruchira Sen, Rhitoban Raychoudhury

**Affiliations:** RNA Therapeutics Institute, University of Massachusetts Chan Medical School, Worcester, Massachusetts, USA; Department of Biological Sciences, Indian Institute of Science Education and Research Mohali (IISER Mohali), Mohali, Punjab, India; PG Department of Zoology, Sri Guru Gobind Singh College, Sector 26, Chandigarh, India

**Keywords:** *Wolbachia*, Endosymbiont, *Nasonia vitripennis*, Heat stress

## Abstract

Insects need to adapt and survive through the changing climate by regulating their physiological functions. Global rise in temperature is the most challenging condition which threatens their survival. Parasitoid insects generally require greater physiological adaptations to rising temperature as they have lower thermal limits and more metabolic constrains than most other insects. Endosymbionts are known to mediate thermal stress fortitude of their hosts. In this study, we report *Wolbachia* mediated tolerance against elevated temperature of its parasitoid host *Nasonia vitripennis*. *N. vitripennis* males and females from single *Wolbachia* supergroup A, supergroup B, double infection AB and uninfected lines were exposed to three different temperatures of 30°C, 32°C, and 37°C for 24 hours at their third instar larval stage. Although the heat exposure did not show any impact on CI phenotype caused by the males, *Wolbachia* infected males and females show higher longevity, fecundity and slower sperm depletion as compared to the uninfected line. The recently cured lines from the *Wolbachia* infected lines lost the advantage and had comparable longevity, fecundity and sperm depletion rate with the uninfected. We also observed that supergroup B infected line subjected to 34°C and 37°C of elevated temperature showed higher longevity, and fecundity at when compared to males and females of supergroup A infected lines exposed to the same temperatures. These findings can also explain the maintenance of these *Wolbachia* infections in their parasitoid hosts even it comes with significant physiological cost on host physiology.

## Introduction

Insects as poikilotherms (May 1979), need to adapt to the changes in their environment to survive in a wide variety of temperature ranges. Physiological and behavioral adaptations help insects survive these fluctuations. While the vast majority of the insects are ectotherms, some are considered heterotherms (May 1979; Stone and Purvis, 1992). Deviation from the optimum temperature range can lead to heat or cold stress which can have a detrimental impact on insect physiology and metabolism (Kingsolver et al., 2013; Nyamukondiwa et al., 2018; Chen et al., 2019). Insects being small in size are susceptible to changes in abiotic factors, especially temperature (Colinet et al., 2015). The effects of heat stress have been widely studied in a variety of insect species. Changes in environmental temperature are known to have direct effects on behaviors like courtship, oviposition, mating (Wilkes, 1959; Nguyen et al., 2013; Moiroux et al., 2014) and fitness components like fecundity, life span and rate of development (Taylor, 1979; Carroll and Quiring, 1993; Ju et al., 2011) across the sexes. In many insects, heat stress is also known to negatively impact metabolism, respiration and the endocrine system (Neven, 2000). In *D. melanogaster* a short-term exposure to high temperature significantly impaired reproductive performance for both the sexes (Meena et al., 2024a, 2024b). Thermal stress dependent body fat reduction also depletes energy reserve (Klepsatel et al., 2016). In many cases various adaptive responses like regulation of various metabolites are the adaptive responses to compensate for the physiological stress incurred with heat stress (Schou et al., 2017). However, such adaptive responses alone cannot explain the survival of the vast array insect species under the events of global climate change and rising temperatures.

Endosymbionts can play crucial roles in insect physiology and nutrition (Douglas, 2009; Klepzig et al., 2009; Ferrari and Vavre, 2011). Many symbionts are known to mediate the thermal stress tolerance of their host (Feldhaar, 2011). For example, Rickettsia-free strains of *Bemisia tabaci* show significantly higher mortality rates than the infected strains at elevated temperatures (Brumin et al., 2011). A single nucleotide mutation in the *ibp A* gene of *Buchnera*, the obligate symbiont of aphid *Acyrthosiphon pisum*, leads to the loss of thermal tolerance of the aphid (Dunbar et al., 2007). The absence of the facultative symbionts of *A. pisum* leads to a decrease in the number of offspring produced (Montllor et al., 2002). However, a particular fitness effect against heat stress can be conferred by the presence of a particular symbiont (Russell and Moran, 2006). Thus, both the host and symbiont genotype have a crucial role to play in response to heat stress (Cayetano and Vorburger, 2013).

*Wolbachia* being an endosymbiont, is also known to modulate the host response against sub-lethal temperature exposure. After exposure to heat *Wolbachia*-infected *Drosophila simulans* males sire more viable offspring than *Wolbachia*-uninfected males (Feder et al., 1999). The effect of *Wolbachia* also varies with the genetic makeup of the strains. *D. melanogaster* with *wMelCS Wolbachia* infection shows higher survival rates after heat exposure while the same species with *wMelPop* infection shows decreased survival rates (Gruntenko et al., 2017). The presence of *Wolbachia* positively influences the egg hatching rates in *D. suzukii* (Saeed et al., 2018).

The effect of heat exposure in parasitoid wasps has an ecological and agronomic interest because of their use as biological control agents for invasive species or agricultural pests naturally (Chirault et al., 2015; Skendžić et al., 2021). For example, in *Anisopteromalus calandrae*, a parasitoid wasp, the males show decreased sperm count after getting exposed to high temperatures during the early pupal stage (Chevrier et al., 2019). In another parasitoid wasp, *Aphidius colemani*, heat exposure during immature stages of development leads to detrimental effects on emergence rate, sex ratio, egg load, antennal symmetry, and courtship behavior (Jerbi-Elayed et al., 2015). In the flies *Bradysia odoriphaga* and B. *difformis*, exposure to high temperatures of 36°C and 38°C resulted in decreased survival rate, longevity, and reproductive capacities (Zhu et al., 2017).

Heat stress effects have also been studied on the parasitoid wasp *N. vitripennis*. Male *N. vitripennis* showed a significantly lower sperm content when they were exposed to a sub-lethal temperature of 36°C at the first pupal stage of development (Chirault et al., 2015). However, this exposure did not affect their longevity or emergence rates. Since *N. vitripennis* has a cosmopolitan distribution (Whiting, 1967), there might be locally adapted populations capable of eliciting variable responses against temperature-exposure. Hence, the response to heat exposure may vary between populations of different geographical locations and can be dependent on the genotype (Hidalgo et al., 2019a). Moreover, *N. vitripennis* is naturally infected with two *Wolbachia* supergroup infections, one each from supergroup A and supergroup B (Perrot-Minnot et al., 1996). Males infected with one supergroup shows partial or complete cytoplasmic incompatibility (CI) with uninfected females and females infected with the other supergroup. Therefore, these two infections are bidirectionally incompatible with each other and also induces CI with *Wolbachia*-free strains of *N. vitripennis.* These Wolbachia infections incur a physiological “cost” on both sexes of the host (Tiwary et al., 2022) but their role, if any, in host responses against elevated temperatures has not been studied.

This study investigates the physiological and behavioral responses of the *Wolbachia*-infected parasitoid host *N. vitripennis* against elevated temperatures. The study also investigates the role of a particular *Wolbachia* supergroup in the responses of the host against heat exposure. Single infection lines of supergroup A and supergroup B infections along with uninfected and double infection lines were exposed to elevated temperatures of 30°C, 32°C, and 34°C at the early pupal stage (Day 7 for males and Day 8 for females) for 24 hours. The control populations were maintained at 25°C. The effect of the presence of *Wolbachia* infections in the heat-exposed males and females for traits like life span and sperm depletion (in males) were investigated. The results suggest that the presence of *Wolbachia* increases the tolerance of the host against elevated temperatures. (Perrot-Minnot et al., 1996) (Bordenstein et al., 2003) (Perrot-Minnot et al., 1996) (Perrot-Minnot et al., 1996).

## Materials and methods

### N. vitripennis lines andWolbachia infections

The *N. vitripennis* NV-PU-14 line was originally obtained from the wild in Mohali, Punjab, India and maintained in the lab. NV-PU-14 served as the source strain to generate uninfected, single *Wolbachia* supergroup A and single *Wolbachia* supergroup B wasp lines. The NV-PU-14 lines used in this study, their *Wolbachia* infections and nomenclature have been extensively described in Tiwary et al., 2022. The double-infected *N. vitripennis* line was named as, *w*A*w*B(PU), the uninfected line was named as 0(PU), single supergroup A line was named *w*A(PU), and single supergroup B infection line was named *w*B(PU) were used in this study (Tiwary et al., 2022). Further, the recently cured lines 0(*w*A PU), 0(*w*B PU), and 0(*w*A*w*B PU) were also used in the study. All these lines were raised on *Sarcophaga dux* fly pupae with a generation time of 14-15 days at 25⁰C, 60% humidity, and a continuous daylight cycle.

### Heat exposure

The lines were subjected to heat exposure at three different temperatures of 30°C, 32°C, and 37°C for 24 hours at the third instar larval stage (within the host pupae) of their development (Day 7 for males and Day 8 for females after oviposition at 25°C). After 24 hours, the lines were kept at 25°C for development. The control sets for all the lines were maintained without heat exposure at 25°C. The heat-exposed *Wolbachia* infected lines were named in accordance with the exposure temperature namely: 0(PU)^30^, *w*A(PU)^30^ *w*B(PU)^30^, *w*A*w*B(PU)^30^ (for 30°C); 0(PU)^32^, *w*A(PU)^32^*, w*B(PU)^32^, *w*A*w*B(PU)^32^ (for 32°C) and 0(PU)^37^, *w*A(PU)^37^, *w*B(PU)^37^, *w*A*w*B(PU)^37^ (for 37°C). The recently cured lines were also named in accordance with the exposure temperature, 0(*w*A PU)^30^, 0(*w*B PU)^30^, 0(*w*A*w*B PU)^30^ (for 30°C); 0(*w*A PU)^32^, 0(*w*B PU)^32^, 0(*w*A*w*B PU)^32^ (for 32°C); and 0(*w*A PU)^37^, 0(*w*B PU)^37^, and 0(*w*A*w*B PU)^37^ (for 37°C).

### Effect on Cytoplasmic Incompatibility (CI)

To study the effect of heat exposure on *Wolbachia*-induced CI phenotype on the males, heat-exposed males of the three infected lines *w*A(PU), *w*B(PU), and *w*A*w*B(PU) were mated with 0(PU) females. Each heat-exposed male was given a virgin female to mate in a ria vial. After the confirmation of mating through observation, the males were removed. Each mated female was hosted with one *Sarcophaga* fly pupae for 24 hours. The females were removed after 24 hours, and the parasitized pupae were kept for emergence at 25°C. Untreated males from the three infected lines mated with 0(PU) females and females of the same *Wolbachia* infection were used as controls. The progeny sizes and sex ratio were counted by a double-blind assay. To estimate CI, the progeny size of each heat-exposed line was compared with the controls using the Mann-Whitney U test.

### Longevity and sperm depletion after heat exposure

To test whether the presence of *Wolbachia* has any influence on the tolerance of the host against heat, the longevity and the number of daughters produced were compared between the lines subjected to heat exposure and the control.

For longevity, emerging adult wasps of both sexes from the heat-exposed and control lines were kept individually in ria vials at 25°C, without any additional nutrition. Survival following emergence was measured by counting the number of dead individuals every 6 hours using the same protocol as described by Tiwari et al (Tiwary et al., 2022) Log Rank Statistics was used to identify differences between lines with a significance level of 0.05.

To assess the effect of heat expose on sperm depletion of the males, heat-exposed males were mated with females of the same *Wolbachia* infection. All successfully mated females were then hosted individually with one fly pupa for 24 hours. These were kept at 25°C for the offspring to emerge which were later counted for progeny family size and number of female offsprings (daughters) produced by randomizing the ria vials in a double-blind assay. The progeny size and female progeny size of the groups were compared using the Kruskal-Wallis test Mann-Whitney U test was used to compare two groups.

## Statistical Analysis

Statistical analysis was conducted using R version 4.5.2.

## Results

### Heat exposure does not have any effect on *Wolbachia* induced CI phenotype

To test whether the exposure to sub-lethal temperature has any effect on *Wolbachia*-induced CI phenotype, heat-exposed males at 32°C (*w*A(PU)^32^, *w*B(PU)^32^, *w*A*w*B(PU)^32^ and 37°C (*w*A(PU)^37^, *w*B(PU)^37^, *w*A*w*B(PU)^37^) were mated with 0(PU) females. The control males (*w*A(PU), *w*B(PU), and *w*A*w*B(PU) (not exposed to heat expose) were mated with 0(PU) females and females of the same *Wolbachia* infection.

The heat-exposed *w*B(PU)^32^, *w*A*w*B(PU)^32^ and *w*B(PU)^37^, *w*A*w*B(PU)^37^ males showed complete CI with 0(PU) females (Figure 1B, C). This was evident with all-male brood as progenies. Like the controls, *w*A(PU) also showed incomplete CI with 0(PU). This suggests that heat expose does not have any effect on *Wolbachia* induced CI phenotype in *N. vitripennis*.

**Figure 1.**
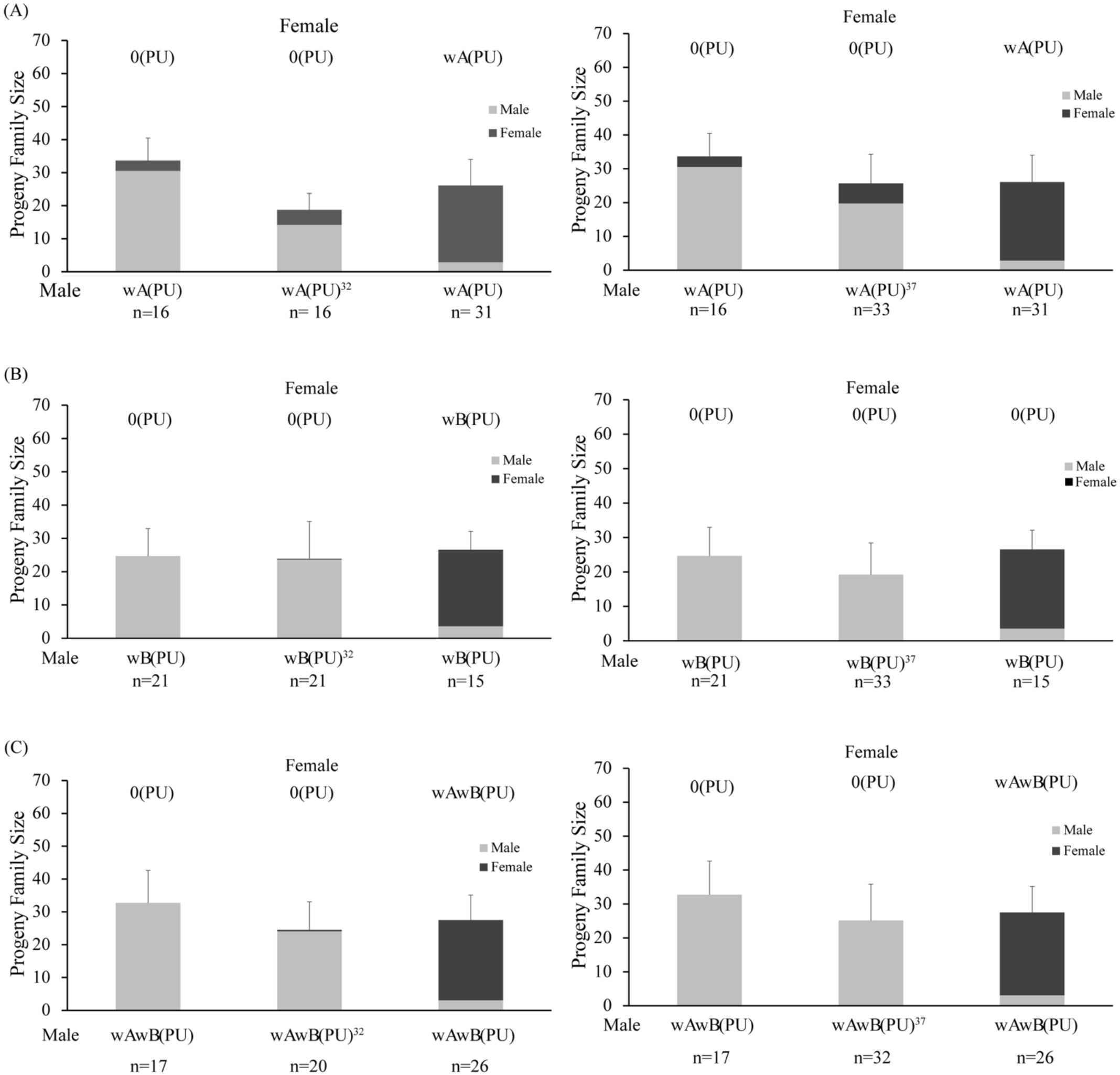
CI (represented by progeny size) resulting from the crosses for the heat-exposed males in comparison to control. The heat-exposed males (central bars) were mated with 0(PU) females. Unexposed *w*A(PU), *w*B(PU), and *w*A*w*B(PU) males were used as controls and were mated with 0(PU) females (left bars) and females of the same line (right bars). (A) CI cross for *w*A(PU)^32^, *w*A(PU)^37^ males. (B) CI cross for *w*B(PU)^32^, *w*A(PU)^37^ males. (C) CI cross for *w*A*w*B(PU)^32^ *w*A*w*B(PU)^37^ males.

### The presence of *Wolbachia* increases the tolerance of both males and females against heat exposure

The effect of *Wolbachia* infections on the survival of heat-exposed male and female wasps was investigated. The heat-exposure was given at three different temperatures, 30°C, 32°C, and 37°C. As figure 2(A) indicates, among the females exposed to 30°C, the *Wolbachia* infected females had a significantly longer life span when compared to the uninfected line. *w*A*w*B(PU)^30^ and *w*B(PU)^30^ females had longer life span when compared to 0(PU)^30^ {χ^2^=6.58, p < 0.05 for *w*A*w*B(PU)^30^ and χ^2^=3.95, p < 0.05 for *w*B(PU)^30^}.

**Figure 2:**
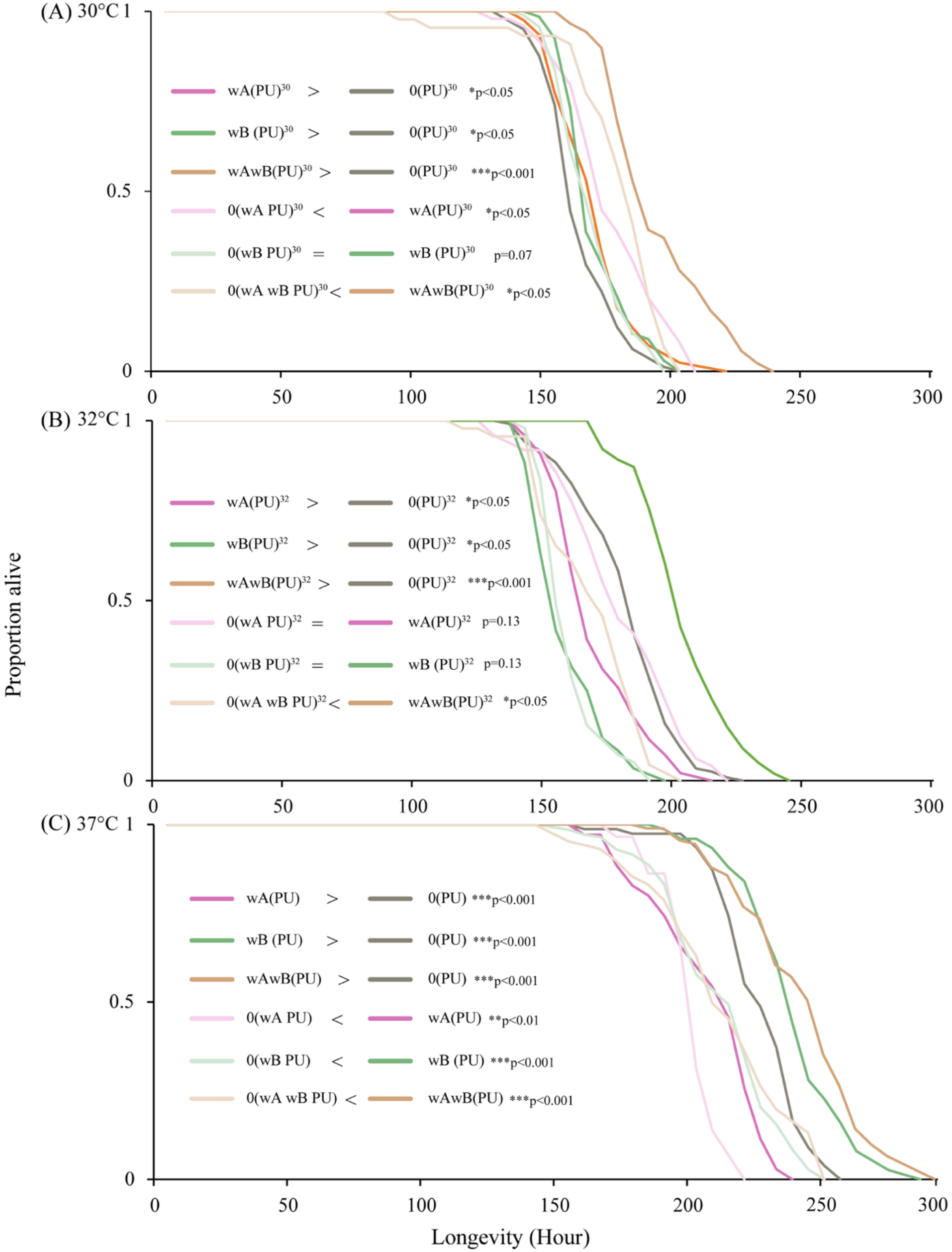
**(A). Lifespan of females exposed to heat at 30°C.** Sample sizes for the four infections 0(PU)^30^, *w*A(PU)^30^, *w*B(PU) ^30^, *w*A*w*B(PU) ^30^ [ n=28, n=33, n=62 and n=79 respectively] and the recently cured lines 0(*w*A PU) ^30^, 0(*w*B PU) ^30^, 0(*w*A*w*B PU) ^30^ [n=57, n=71, and n=65 respectively]. The significance was calculated using Log Rank statistics with a significance level of 0.05. **(B) Lifespan of females exposed to heat at 32°C.**. Sample sizes for the four infections 0(PU)^32^, *w*A(PU)^32^, *w*B(PU)^32^, *w*A*w*B(PU)^32^ [ n=99, n=59, n=53 and n=62 respectively] and the recently cured lines 0(*w*A PU)^32^, 0(*w*B PU)^32^, 0(*w*A*w*B PU)^32^ [n=13, n=147, and n=121 respectively]. The significance was calculated using Log Rank statistics with a significance level of 0.05. **(C) Lifespan of females exposed to heat at 37°C.**. Sample sizes for the four infections 0(PU)^37^, *w*A(PU)^37^, *w*B(PU)^37^, *w*A*w*B(PU)^37^ [ n=78, n=35, n=75 and n=91 respectively] and the recently cured strains 0(*w*A PU)^37^, 0(*w*B PU)^37^, 0(*w*A*w*B PU)^37^ [n=29, n=142, and n=90 respectively]. The significance was calculated using Log Rank statistics with a significance level of 0.05.

However, *w*A(PU)^30^ females, as an exception, had a life span comparable to that of 0(PU)^30^ females (χ^2^=0.032, p = 0.85). To test if the phenotype is influenced by the host genetic background, the life span of the recently cured lines was compared with their infected counterparts. The three recently cured lines 0(*w*A PU)^30^ {χ^2^=5.035, p < 0.05 for *w*A(PU)^30^}, 0(*w*B PU)^30^ {χ^2^=22.71, p < 0.01 for *w*B(PU)^30^}, and 0(wAwB PU)^30^ {χ^2^=37.83, p < 0.001 for *w*A*w*B(PU)^30^} showed significant decrease in their life spans when compared to their infected counterparts.

Similarly, at 32°C {figure 2(B)}, the *Wolbachia* infected lines had a significantly longer life span when compared to the uninfected line. *w*A*w*B(PU)^32^ and *w*B(PU) ^32^ had longer life span when compared to 0(PU) ^32^ {χ^2^=14.8, p < 0.001 for *w*A*w*B(PU) and χ^2^=14.84, p < 0.001 for *w*B(PU)}. This was followed by *w*A(PU) ^32^ which also has a significantly longer life span when compared to 0(PU)^32^ (χ^2^=19.0, p < 0.01). The recently cured lines 0(*w*A PU)^32^ {(χ^2^=7.63, p < 0.001 for *w*A(PU)^32^}, 0(*w*B PU)^32^ {(χ^2^=33.82, p < 0.001 for *w*A(PU)^32^} and 0(*w*A*w*B PU)^32^ {(χ^2^=41.91, p < 0.001 for *w*A(PU)^32^} showed a significant decrease in their life span from their parent infection lines.

Even at 37°C, as shown in figure 2(C), *w*A*w*B(PU)^37^ and *w*B(PU)^37^ had longer life span when compared to 0(PU)^37^ {χ^2^=14.44, p < 0.001 for *w*A*w*B(PU)^37^ and χ^2^=14.85, p < 0.001 for *w*B(PU)^37^}. However, *w*A(PU)^37^ was an exception, where 0(PU)^37^ had a longer life span than *w*A(PU)^37^ (χ^2^=19.91, p < 0.01). Again, what is consistent is the decrease in life span of the recently cured lines 0(*w*A PU)^37^ {(χ^2^=10.50, p < 0.001 for *w*A(PU)^37^}, 0(*w*B PU)^37^{(χ^2^=64.47, p < 0.001 for *w*B(PU)^37^} and 0(*w*A*w*B PU)^37^ {(χ^2^=52.36, p < 0.001 for *w*A*w*B(PU)^37^} from their parental infected lines.

In the case of males, at 30°C {figure 3(A)}, the infected *Wolbachia* lines had significantly longer life span when compared to the uninfected line. *w*A(PU)^30^, *w*B(PU)^30^ and *w*A*w*B(PU)^30^ had longer life span when compared to 0(PU)^30^ {χ^2^=4.90, p < 0.05 for *w*A(PU)^30^, χ^2^=4.34, p < 0.05 for *w*B(PU)^30^ and χ^2^=70.15, p < 0.001 for *w*A*w*B(PU)^30^}. The recently cured lines 0(*w*A PU)^30^ {χ^2^=11.9, p < 0.05 for *w*A(PU)^30^}, and 0(*w*A*w*B PU)^30^ {χ^2^=11.06, p < 0.05 for *w*A*w*B(PU)^30^} showed significant decrease in life span when compared to the parent infection lines. However, 0(*w*B PU)^30^ (χ^2^=3.25, p = 0.07) as an exception was still comparable to the parent line *w*B(PU)^30^.

**Figure 3.**
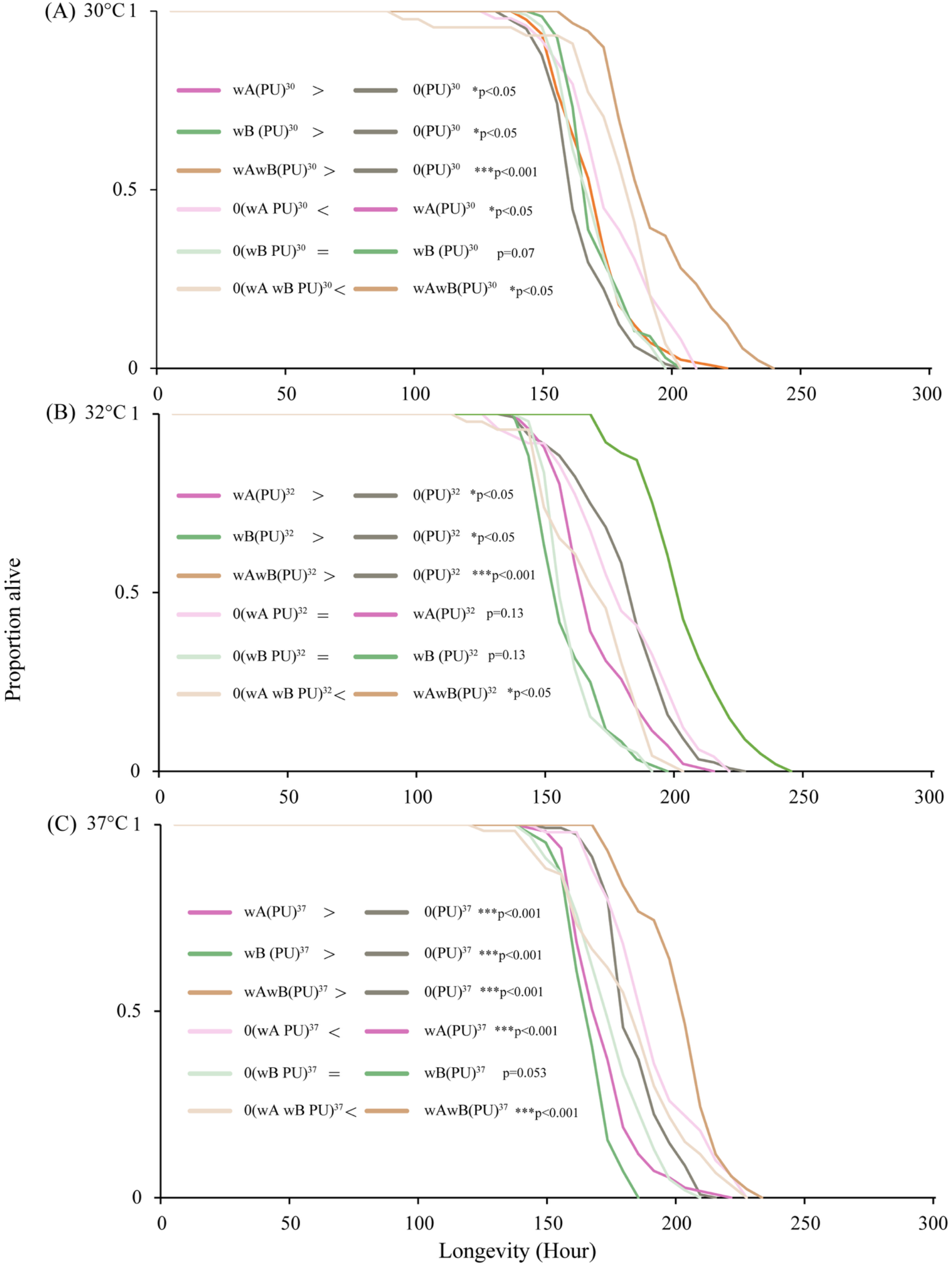
**(A). Lifespan of males exposed to heat at 30°C.** Sample sizes for the four infections 0(PU)^30^, *w*A(PU)^30^, *w*B(PU)^30^, *w*A*w*B(PU)^30^ [ n=81, n=124, n=67 and n=89 respectively] and the recently cured strains 0(*w*A PU)^30^, 0(*w*B PU)^30^, 0(*w*A*w*B PU)^30^ [n=49, n=93, and n=44 respectively]. The significance was calculated using Log Rank statistics with a significance level of 0.05. **(B). Lifespan of males exposed to heat at 32°C.** Sample sizes for the four infections 0(PU)^32^, *w*A(PU)^32^, *w*B(PU)^32^, *w*A*w*B(PU)^32^ [ n=120, n=97, n=60 and n=101 respectively] and the recently cured lines 0(*w*A PU)^32^, 0(*w*B PU)^32^, 0(*w*A*w*B PU)^32^ [n=49, n=98, and n=46 respectively]. The significance was calculated using Log Rank statistics with a significance level of 0.05. **(C). Lifespan of males exposed to heat at 37°C.** Sample sizes for the four infections 0(PU)^37^, *w*A(PU)^37^, *w*B(PU)^37^, *w*A*w*B(PU)^37^ [ n=116, n=111, n=84 and n=86 respectively] and the recently cured lines 0(*w*A PU)^37^, 0(*w*B PU)^37^, 0(*w*A*w*B PU)^37^ [n=50, n=100, and n=60 respectively]. The significance was calculated using Log Rank statistics with a significance level of 0.05.

Interestingly, at 32°C {figure 3(B)} the infection lines of *w*A(PU)^32^ and *w*B(PU)^32^ had shorter life span as compared to 0(PU)^32^ {(χ^2^=16.73, p < 0.001 for *w*A(PU)^32^ and χ^2^=54.63, p < 0.001 for *w*B(PU)^32^}. The recently cured lines 0(*w*A PU)^32^ (χ^2^=2.25, p = 0.13) and 0(*w*B PU)^32^ (χ^2^=2.25, p = 0.13) also had comparable life span to their parental infected lines *w*A(PU)^32^ and *w*B(PU)^32^ respectively. However, the double infection line *w*A*w*B(PU)^32^ (χ^2^=26.70, p < 0.001) showed longer life span than 0(PU)^32^. The recently cured line of 0(*w*A*w*B PU)^32^ also showed a significant reduction in its life span compared to *w*A*w*B(PU)^32^ (χ^2^=26.63, p < 0.001).

Even at 37°C {figure 3(C)}, the infection lines of *w*A(PU)^37^ and *w*B(PU)^37^ had shorter life span as compared to 0(PU)^37^ {(χ^2^=49.79, p < 0.001 for *w*A(PU)^37^ and χ^2^=71.48, p < 0.001 for *w*B(PU)^37^}. The recently cured line 0(*w*A PU)^37^ (χ^2^=24.22, p < 0.001) had longer life span than *w*A(PU)^37^. 0(*w*B PU)^37^ (χ^2^=3.74, p = 0.053) also had comparable life span to that of their parent infection lines *w*B(PU)^37^. However, the double infection line *w*A*w*B(PU)^37^ (χ^2^=19.19, p < 0.001) showed longer life span than 0(PU)^37^. The recently cured line of 0(*w*A*w*B PU)^37^ also showed significant reduction in its life span when compared to *w*A*w*B(PU)^37^ (χ^2^=16.09, p < 0.001).

### *Wolbachia* infected males sire more daughters than the uninfected males upon heat exposure

To test whether heat exposure affects the reproductive capability of the males, the number of female offspring (daughters) sired by the heat-exposed males, with an untreated female of the same genotype were enumerated. At 30°C significant differences were observed in the number of daughters produced between the different *N. vitripennis* lines (Kruskal-Wallis: H=13.02, p < 0.05, Figure 4a). Heat exposed (30 C) males with *Wolbachia* supergroups B [*w*B(PU)^30^] and both A and B [*w*A*w*B(PU)^30^] infections (MWU, U=981.5, p < 0.01 for B U=416.5, p < 0.05 for AB), sired more daughters than uninfected males 0(PU)^30^. *w*A(PU)^30^ however had similar number of daughters produced when compared to 0(PU)^30^ (MWU: U=749.5, p = 0.4).

**Figure 4.**
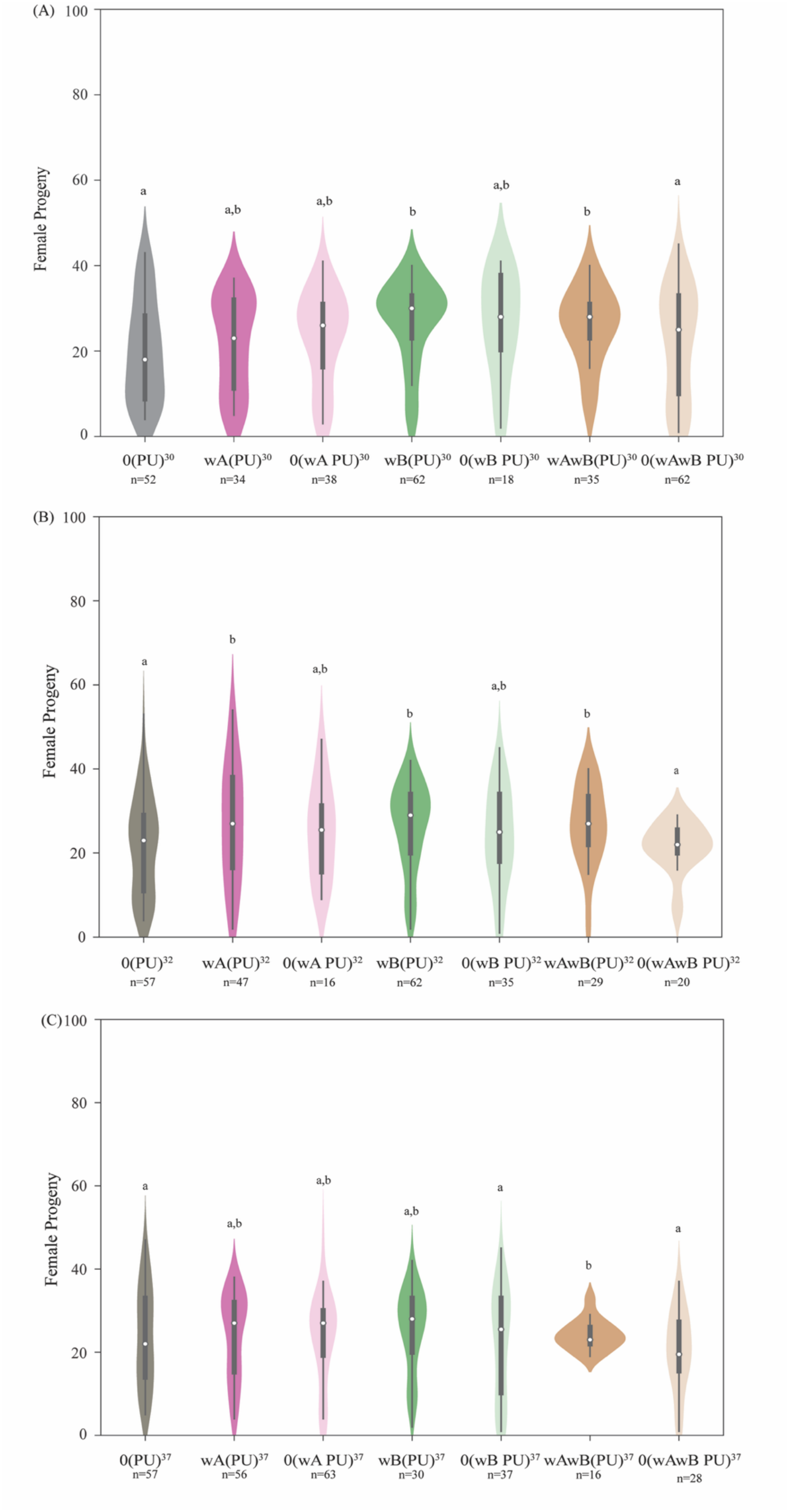
**(A). Number of daughters produced by the males exposed to heat at 30°C.** The differences were calculated using the Mann-Whitney U test with a significance level of 0.05. **(B). Number of daughters produced by the males exposed to heat at 32°C.** The differences were calculated using the Mann-Whitney U test with a significance level of 0.05. **(C). Number of daughters produced by the males exposed to heat at 37°C.** The differences were calculated using the Mann-Whitney U test with a significance level of 0.05.

The recently cured 0(*w*A*w*B PU)^30^ line showed significant reduction in the number of daughters produced as compared to the infected counterpart *w*A*w*B(PU)^30^ (MWU: U=804, p < 0.05). while 0(*w*A PU)^30^ {MWU: U=599, p = 0.89 for *w*A(PU)^30^}, and 0(*w*B PU)^30^ {MWU: U=504.5, p = 0.87 for *w*B(PU)^30^} did not show any difference from their infected counterparts.

At 32°C {figure 4(B)**}** *w*A(PU)^32^ (MWU: U=1014, p < 0.05) *w*B(PU)^32^ (MWU: U=1310, p < 0.05) and *w*A*w*B(PU) ^32^ (MWU: U=625, p < 0.05), males produced more daughters than 0(PU)^32^. The recently cured 0(*w*A*w*B PU)^32^ strain showed significant reduction in the number of daughters produced as compared to the infected counterpart *w*A*w*B(PU)^32^ (MWU: U=789, p < 0.05). while 0(*w*A PU)^32^ {MWU: U=558, p = 0.89 for *w*A(PU)^32^}, and 0(*w*B PU)^32^ {MWU: U=523.5, p = 0.87 for *w*B(PU)} did not show any difference from their infected counterparts.

However, at 37°C {figure 4(C)}, *w*A(PU)^37^ (MWU: U=1383, p = 0.7) and *w*B(PU)^37^ (MWU: U=1418.5, p = 0.21), had similar number of daughters when compared to 0(PU)^37^. Only *w*A*w*B(PU)^37^ (MWU: U=994, p < 0.05) had more number of daughters produced than 0(PU). Also, upon removal of *Wolbachia*, only 0(wAwB PU)^37^ (MWU: U=919, p < 0.05) line showed significant decrease in the number of daughters produced.

## Discussion

Thermal exposure negatively regulates the physiology and reproduction of host insects (Marshall and Sinclair, 2010; González-Tokman et al., 2020). The presence of endosymbionts is known to influence such host responses against sub-lethal temperatures (Montllor et al., 2002; Russell and Moran, 2006; Su et al., 2013). (Hidalgo et al., 2019b). Similarly, *Wolbachia* has been reported to increase the host tolerance against high temperature exposure effects (Hague et al., 2020; Mazzucco et al., 2020). Heat stress has also been reported to have several negative consequences on fitness (adult longevity), development (pupal development time), physiology (dry mass, body water content, metabolic profiles), allometry (inter-orbital distance) in *N. vitripennis* (Hidalgo et al., 2019b). Our results signify the important role played by *Wolbachia* in *N. vitripennis* responses against high temperature. Altogether, these new results suggest that the presence of *Wolbachia* provides resistance against the drastic effects of elevated temperature.

Even if the males, at an early stage of the development, were exposed to temperatures of 32° and 37°, it did not lead to an effect on CI phenotype when the exposed males were mated with uninfected females. This suggests that *Wolbachia* in these males remains functional and a 24-hour exposure does not influence the presence of *Wolbachia*. However, it’s conceivable that elevated temperature might influence the overall density of these *Wolbachia* supergroup infections, which remains to be tested.

Our results observe that for most cases, the *Wolbachia* infected lines are more tolerant towards elevated temperatures than the uninfected line. However, there were sex-specific variations in the phenotype where, in the case of females, the *Wolbachia* infected lines *w*B(PU) and *w*A*w*B(PU) had longer life spans than the cured 0(PU) at all the high temperature exposures. However, *w*A(PU) had a longer life span only at 32°C. In the case of males, *w*A*w*B(PU) showed a longer life span in all the temperature treatments, while *w*A(PU) and *w*B(PU) showed decreased lifespan than 0(PU) at 32°C and 37°C. Both the single infection lines had a longer life span than 0(PU) only at 30°C. The recently cured lines 0(*w*A PU), 0(*w*B PU), and 0(*w*A*w*B PU) showed a decrease in the life span from their parent lines at all the elevated temperatures in the females. This indicates that the tolerance towards elevated temperature in terms of longer life span is because of the presence of *Wolbachia* and is not influenced by the host genotype. (Hidalgo et al., 2019b)

Our results suggest that the presence of *Wolbachia* leads to resistance against quicker sperm depletion for the males exposed to elevated temperatures. *w*B(PU) and *w*A*w*B(PU) males produced more daughters than 0(PU) for all the elevated temperatures. *w*A(PU) as an exception had more daughters than 0(PU) for 32°C exposure only. As only males were given heat shock, a decrease in the number of female progenies for 0(PU) can be a consequence of sperm depletion. The heat-exposed 0(PU) males possibly had fewer spermatozoa to fertilize the females as compared to the infected males. As *N. vitripennis* males are prospermatogenic (Boivin et al., 2005) and *Wolbachia* is not found in mature sperm (Bressac, Christophe, 1993; Snook et al., 2000; Clark et al., 2002), we also infer that *Wolbachia* provides resistance against heat at the stage of sperm production.

These experiments suggest a higher tolerance of supergroup B *Wolbachia* infection than supergroup A infection. Supergroup B provides tolerance against heat at all the three temperatures for both the sexes of the host while supergroup A infections do so only for 30°C. The results of temperature preference for a particular *Wolbachia* supergroup are similar to another report in *Drosophila* species (Hague et al., 2020) where *w*Ri and *w*HA in *D. simulans* was observed to prefer a lower temperature while *w*Mau in *D. mauritiana* preferred a warmer temperature.

Previous studies in *N. vitripennis* have suggested the existence of “Genotype-by-Environment” Interactions for many physiological traits, suggesting that the response against adverse temperatures can also be heritable (Hidalgo et al., 2019b). Our results suggest the concept of “Genotype-endosymbiont-environment” interaction where presence of an endosymbiont-type can alter the host responses against adverse temperatures. Our study paves the way for a broader investigation into the effect of presence/absence of different endosymbionts on its host’s phenotypical adjustments in response to adverse climatic conditions.

The study also answers the question of the maintenance of these *Wolbachia* as single and multiple supergroup infections within one host. N. vitripennis is known to bear a “cost” for the maintenance of these single and multiple Wolbachia supergroup infections (Tiwary et al., 2022). While protection against viruses (Ye et al., 2013; Gong et al., 2020; Pimentel et al., 2021) (Ye et al., 2013; Gong et al., 2020; Pimentel et al., 2021) remains one of the most prominent reasons for the maintenance of these infections, *Wolbachia*-induced modulation of host fitness at elevated temperatures can also be an important aspect of *Wolbachia*-host interactions. It would also be interesting to study whether the phenotypic variations because of *Wolbachia* infection in the host is limited to local adaptive populations or whether it’s a global phenomenon with hosts from Orders other than hymenopterans as well.

## Acknowledgments

We thank the Indian Institute of Science Education and Research (IISER) Mohali for the funding and graduate fellowship for AT. Partial funding was obtained from Grant No. BT/PR14278/BRB/10/1417/2015, Department of Biotechnology, Government of India, awarded to Nagaraj Guru Prasad (Associate Professor, Biological Sciences, IISER Mohali) and RR.

## Author Contribution

AT conceived the idea and planned the study. AT performed the experiments. AT collected the data. AT analyzed the data. AT, RS, and RR were involved in data representation. AT, RS and RR wrote the manuscript.

## Supplementary information for publication

**Table 1(A).**
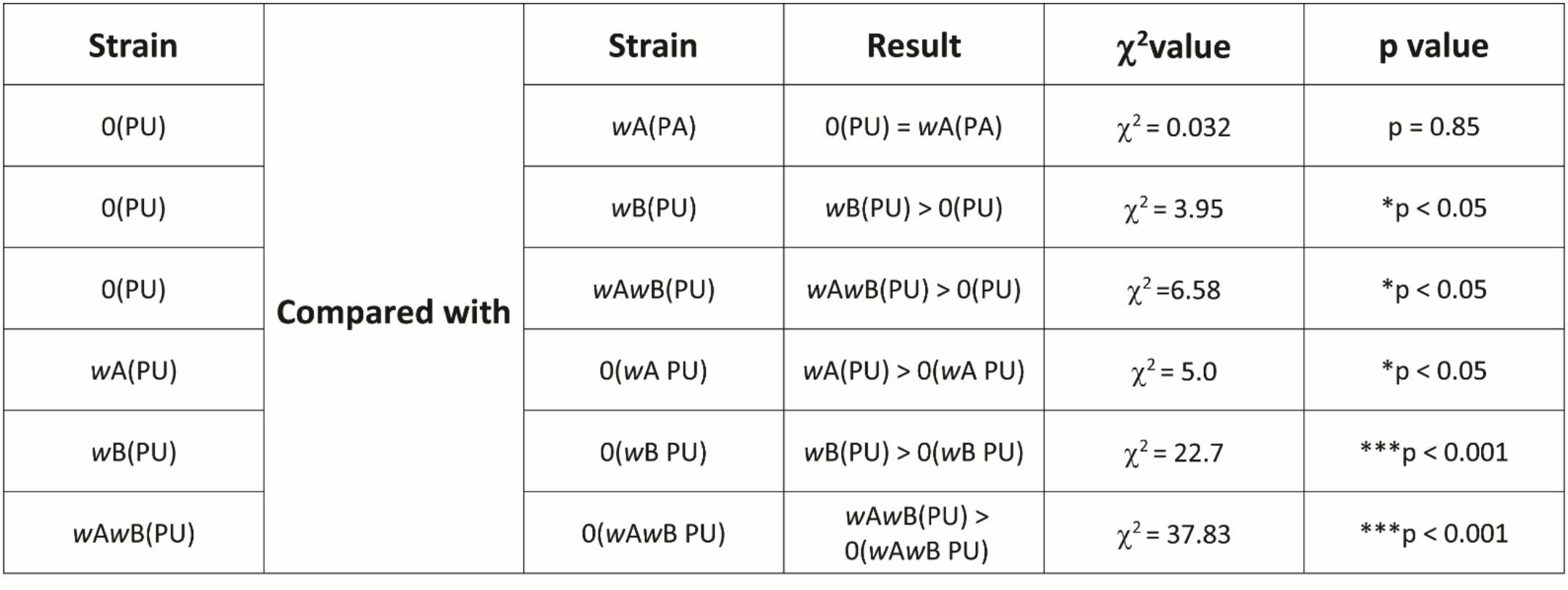
Lifespan of females exposed to heat at 30°C. Sample sizes for the four infections 0(PU)^30^, *w*A(PU)^30^, *w*B(PU) ^30^, *w*A*w*B(PU) ^30^ [n=28, n=33, n=62 and n=79 respectively] and the recently cured lines 0(*w*A PU) ^30^, 0(*w*B PU) ^30^, 0(*w*A*w*B PU) ^30^ [n=57, n=71, and n=65 respectively]. The significance was calculated using Log Rank statistics with a significance level of 0.05.

| **Strain** | **Compared with** | **Strain** | **Result** | **χ<sup>2</sup>value** | **p value** |
|---|---|---|---|---|---|
| 0(PU) |  | *w*A(PA) | 0(PU) = *w*A(PA) | χ<sup>2</sup> = 0.032 | p = 0.85 |
| 0(PU) |  | *w*B(PU) | *w*B(PU) > 0(PU) | χ<sup>2</sup> = 3.95 | *p < 0.05 |
| 0(PU) |  | *w*A*w*B(PU) | *w*A*w*B(PU) > 0(PU) | χ<sup>2</sup> =6.58 | *p < 0.05 |
| *w*A(PU) |  | 0(*w*A PU) | *w*A(PU) > 0(*w*A PU) | χ<sup>2</sup> = 5.0 | *p < 0.05 |
| *w*B(PU) |  | 0(*w*B PU) | *w*B(PU) > 0(*w*B PU) | χ<sup>2</sup> = 22.7 | ***p < 0.001 |
| *w*A*w*B(PU) |  | 0(*w*A*w*B PU) | *w*A*w*B(PU) > 0(*w*A*w*B PU) | χ<sup>2</sup> = 37.83 | ***p < 0.001 |

**Table 1(B).** Lifespan of females exposed to heat at 32°C. Sample sizes for the four infections 0(PU)^32^, *w*A(PU)^32^, *w*B(PU)^32^, *w*A*w*B(PU)^32^ [ n=99, n=59, n=53 and n=62 respectively] and the recently cured lines 0(*w*A PU)^32^, 0(*w*B PU)^32^, 0(*w*A*w*B PU)^32^ [n=13, n=147, and n=121 respectively]. The significance was calculated using Log Rank statistics with a significance level of 0.05.

| **Strain** | **Compared with** | **Strain** | **Result** | **χ<sup>2</sup>value** | **p value** |
|---|---|---|---|---|---|
| 0(PU) |  | *w*A(PA) | *w*A(PA) > 0(PU) | χ<sup>2</sup> = 19.0 | ***p < 0.001 |
| 0(PU) |  | *w*B(PU) | *w*B(PU) > 0(PU) | χ<sup>2</sup> = 14.84 | ***p < 0.001 |
| 0(PU) |  | *w*A*w*B(PU) | *w*A*w*B(PU) > 0(PU) | χ<sup>2</sup> = 14.87 | ***p < 0.001 |
| *w*A(PU) |  | 0(*w*A PU) | *w*A(PU) > 0(*w*A PU) | χ<sup>2</sup> = 7.63 | **p < 0.01 |
| *w*B(PU) |  | 0(*w*B PU) | *w*B(PU) > 0(*w*B PU) | χ<sup>2</sup> = 33.82 | ***p < 0.001 |
| *w*A*w*B(PU) |  | 0(*w*A*w*B PU) | *w*A*w*B(PU) > 0(*w*A*w*B PU) | χ<sup>2</sup> = 41.91 | ***p < 0.001 |

**Table 1(C).** Lifespan of females exposed to heat at 37°C. Sample sizes for the four infections 0(PU)^37^, *w*A(PU)^37^, *w*B(PU)^37^, *w*A*w*B(PU)^37^ [ n=78, n=35, n=75 and n=91 respectively] and the recently cured strains 0(*w*A PU)^37^, 0(*w*B PU)^37^, 0(*w*A*w*B PU)^37^ [n=29, n=142, and n=90 respectively]. The significance was calculated using Log Rank statistics with a significance level of 0.05.

| **Strain** | **Compared to** | **Strain** | **Result** | **χ<sup>2</sup>value** | **p value** |
|---|---|---|---|---|---|
| 0(PU) |  | *w*A(PA) | *w*A(PA) > 0(PU) | χ<sup>2</sup> = 19.91 | ***p < 0.001 |
| 0(PU) |  | *w*B(PU) | *w*B(PU) > 0(PU) | χ<sup>2</sup> = 14.85 | ***p < 0.001 |
| 0(PU) |  | *w*A*w*B(PU) | *w*A*w*B(PU) > 0(PU) | χ<sup>2</sup> = 14.4 | ***p < 0.001 |
| *w*A(PU) |  | 0(*w*A PU) | *w*A(PU) > 0(*w*A PU) | χ<sup>2</sup> = 10.5 | **p < 0.01 |
| *w*B(PU) |  | 0(*w*B PU) | *w*B(PU) > 0(*w*B PU) | χ<sup>2</sup> = 64.4 | ***p < 0.001 |
| *w*A*w*B(PU) |  | 0(*w*A*w*B PU) | *w*A*w*B(PU) > 0(*w*A*w*B PU) | χ<sup>2</sup> = 52.36 | ***p < 0.001 |

**Table 2(A).** Lifespan of males exposed to heat at 30°C. Sample sizes for the four infections 0(PU)^30^, *w*A(PU)^30^, *w*B(PU)^30^, *w*A*w*B(PU)^30^ [ n=81, n=124, n=67 and n=89 respectively] and the recently cured strains 0(*w*A PU)^30^, 0(*w*B PU)^30^, 0(*w*A*w*B PU)^30^ [n=49, n=93, and n=44 respectively]. The significance was calculated using Log Rank statistics with a significance level of 0.05.

| **Strain** | **Compared with** | **Strain** | **Result** | **χ<sup>2</sup>value** | **p value** |
|---|---|---|---|---|---|
| 0(PU) |  | *w*A(PA) | *w*A(PA) > 0(PU) | χ<sup>2</sup> = 4.9 | *p < 0.05 |
| 0(PU) |  | *w*B(PU) | *w*B(PU) > 0(PU) | χ<sup>2</sup> = 4.34 | *p < 0.05 |
| 0(PU) |  | *w*A*w*B(PU) | *w*A*w*B(PU) > 0(PU) | χ<sup>2</sup> =70.15 | ***p < 0.001 |
| *w*A(PU) |  | 0(*w*A PU) | *w*A(PU) > 0(*w*A PU) | χ<sup>2</sup> = 11.9 | *p < 0.05 |
| *w*B(PU) |  | 0(*w*B PU) | *w*B(PU) = 0(*w*B PU) | χ<sup>2</sup> = 3.35 | p = 0.07 |
| *w*A*w*B(PU) |  | 0(*w*A*w*B PU) | *w*A*w*B(PU) > 0(*w*A*w*B PU) | χ<sup>2</sup> = 11.06 | *p < 0.05 |

**Table 2(B).**
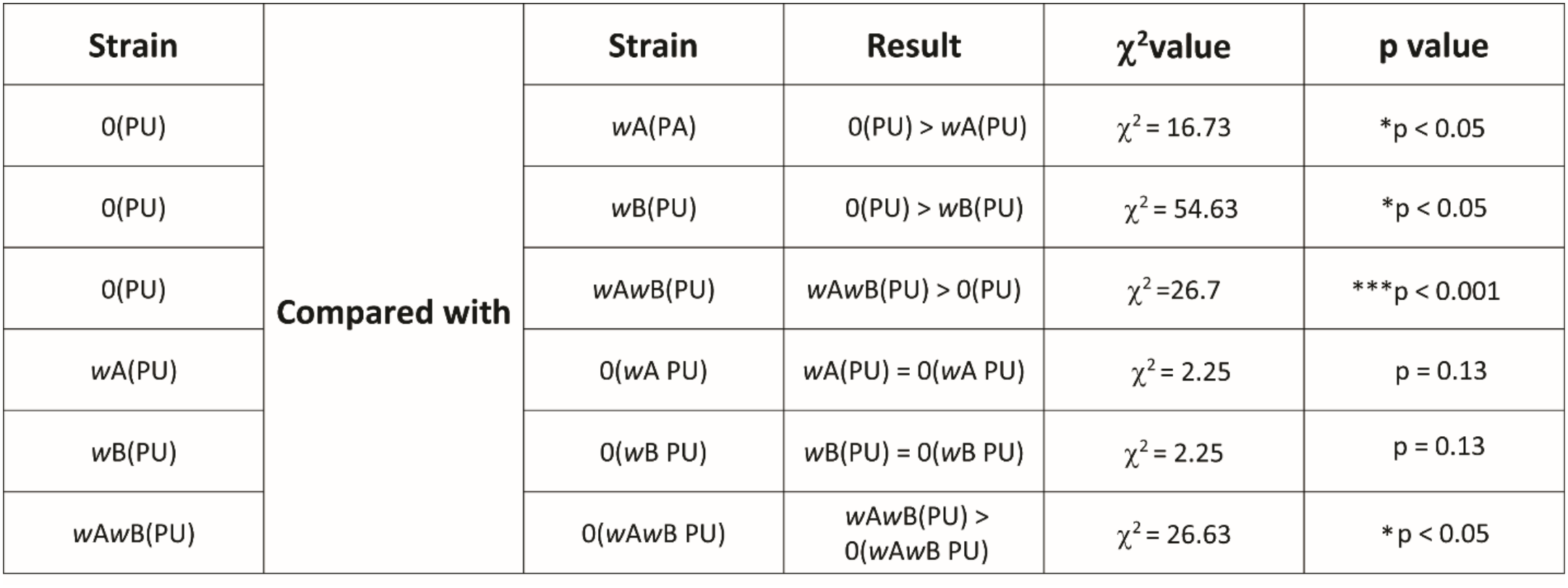
Lifespan of males exposed to heat at 32°C. Sample sizes for the four infections 0(PU)^32^, *w*A(PU)^32^, *w*B(PU)^32^, *w*A*w*B(PU)^32^ [ n=120, n=97, n=60 and n=101 respectively] and the recently cured lines 0(*w*A PU)^32^, 0(*w*B PU)^32^, 0(*w*A*w*B PU)^32^ [n=49, n=98, and n=46 respectively]. The significance was calculated using Log Rank statistics with a significance level of 0.05.

| **Strain** | **Compared with** | **Strain** | **Result** | **χ<sup>2</sup>value** | **p value** |
|---|---|---|---|---|---|
| 0(PU) |  | *w*A(PA) | 0(PU) > *w*A(PU) | χ<sup>2</sup> = 16.73 | *p < 0.05 |
| 0(PU) |  | *w*B(PU) | 0(PU) > *w*B(PU) | χ<sup>2</sup> = 54.63 | *p < 0.05 |
| 0(PU) |  | *w*A*w*B(PU) | *w*A*w*B(PU) > 0(PU) | χ<sup>2</sup> =26.7 | ***p < 0.001 |
| *w*A(PU) |  | 0(*w*A PU) | *w*A(PU) = 0(*w*A PU) | χ<sup>2</sup> = 2.25 | p = 0.13 |
| *w*B(PU) |  | 0(*w*B PU) | *w*B(PU) = 0(*w*B PU) | χ<sup>2</sup> = 2.25 | p = 0.13 |
| *w*A*w*B(PU) |  | 0(*w*A*w*B PU) | *w*A*w*B(PU) > 0(*w*A*w*B PU) | χ<sup>2</sup> = 26.63 | *p < 0.05 |

**Table 2(C).** Lifespan of males exposed to heat at 37°C. Sample sizes for the four infections 0(PU)^37^, *w*A(PU)^37^, *w*B(PU)^37^, *w*A*w*B(PU)^37^ [ n=116, n=111, n=84 and n=86 respectively] and the recently cured lines 0(*w*A PU)^37^, 0(*w*B PU)^37^, 0(*w*A*w*B PU)^37^ [n=50, n=100, and n=60 respectively]. The significance was calculated using Log Rank statistics with a significance level of 0.05.

| **Strain** | **Compared with** | **Strain** | **Result** | **χ<sup>2</sup>value** | **p value** |
|---|---|---|---|---|---|
| 0(PU) |  | *w*A(PA) | 0(PU) > *w*A(PU) | χ<sup>2</sup> = 49.79 | ***p < 0.001 |
| 0(PU) |  | *w*B(PU) | 0(PU) > *w*B(PU) | χ<sup>2</sup> = 71.48 | ***p < 0.001 |
| 0(PU) |  | *w*A*w*B(PU) | *w*A*w*B(PU) > 0(PU) | χ<sup>2</sup> = 19.19 | ***p < 0.001 |
| *w*A(PU) |  | 0(*w*A PU) | 0(*w*A PU) > *w*A(PU) | χ<sup>2</sup> = 24.22 | ***p < 0.001 |
| *w*B(PU) |  | 0(*w*B PU) | 0(*w*B PU) = *w*B(PU) | χ<sup>2</sup> = 3.74 | p = 0.053 |
| *w*A*w*B(PU) |  | 0(*w*A*w*B PU) | *w*A*w*B(PU) > 0(*w*A*w*B PU) | χ<sup>2</sup> = 16.09 | ***p < 0.001 |

